# A Multiscale Open-Quantum-System Framework for Biological Energy-to-Information Conversion Efficiency: The Firefly Bioluminescence Paradigm

**DOI:** 10.64898/2026.11.28.769876

**Authors:** Dhairya Kansal, Sainath Bitragunta

## Abstract

Firefly bioluminescence converts biochemical energy into visible photons at a quantum yield that can approach one-half, a figure that is difficult to reconcile with a purely classical, incoherent picture of molecular relaxation. This paper develops a multiscale quantitative framework that places open-quantum-system theory at the molecular layer of firefly light production and couples it, through explicit rate and information variables, to biochemical regulation and to an information-theoretic description of the resulting optical signal. At the molecular layer, the nonadiabatic passage from the dioxetanone-derived reactive intermediate to the electronically excited oxyluciferin emitter is modeled as a driven, dissipative two-level coherent subsystem embedded in a three-state Lindblad master equation, with explicit radiative, non-radiative and classical quenching channels. Exact propagation of the associated Liouvillian superoperator is used to compute the radiative quantum yield as a function of the coherent coupling strength, the excited-state energy mismatch and the environmental dephasing rate. The results reproduce, within a biologically motivated three-level reduction, an environment-assisted transport regime in which an intermediate dephasing rate maximizes the radiative yield, consistent with the general dephasing-assisted transport mechanism established in photosynthetic light harvesting. A dimensionless regime parameter that compares the coherent transfer time scale with the environmental dephasing time is introduced and used to delineate coherence-dominated, transfer-optimal and Zeno-suppressed regimes. The molecular-layer efficiency is then propagated through a biochemical regulation layer and into a simplified optical-wireless information layer, where it is shown to set an upper bound on the information rate deliverable per unit metabolic energy. The framework is proposed as a falsifiable, parameter-explicit alternative to purely descriptive statements that biological light emission “exploits quantum mechanics,” and as a template for bio-inspired, energy-efficient photonic signaling design.

## I. Introduction

Firefly (*Photinus pyralis* and related lampyrid species) bioluminescence is produced when the enzyme luciferase catalyzes the oxidation of D-luciferin in the presence of adenosine triphosphate (ATP) and molecular oxygen, generating a high-energy dioxetanone intermediate whose decomposition populates the first excited singlet state of oxyluciferin. Radiative relaxation of this excited state yields the characteristic yellow-green flash. Measured bioluminescence quantum yields, defined as the number of emitted photons per luciferin molecule consumed, have been reported in the range of roughly 0.4 to 0.6 under carefully controlled conditions, with an earlier estimate near 0.88 later revised downward by improved total-photon-flux spectrometry to approximately 0.41 [5], [6]. Whichever precise value is adopted, the firefly reaction is widely regarded as one of the most efficient light-producing chemical processes known, and this efficiency depends on suppressing non-radiative loss channels at the level of molecular electronic structure and protein electrostatics [7].

The electronic-structure origin of this efficiency has been investigated extensively with quantum-chemical and quantum mechanics/molecular mechanics (QM/MM) methods, which have identified conical intersections and protein-tuned potential energy surfaces as central features of the decomposition and emission pathway [8], [9]. These studies establish that quantum mechanics is unavoidable at the electronic-structure level of description, since bond breaking, charge transfer and nonadiabatic population transfer between electronic surfaces are intrinsically quantum phenomena. This is a different and considerably more modest claim than the assertion, made periodically in the broader quantum-biology literature, that a biological system exploits *functional* quantum coherence, meaning that phase information carried in off-diagonal density-matrix elements is preserved long enough, and is structured in a way that a subsequent biological step can act on it to improve an outcome. The strongest documented case for a functional role of coherence-adjacent open-quantum-system effects is not persistent electronic coherence itself, but environment-assisted quantum transport (ENAQT), in which a finite amount of environmental dephasing increases transport efficiency relative to both the fully coherent and the fully classical limits [2]. Independent re-analyses of the two-dimensional electronic spectroscopy data that originally motivated the long-lived-coherence hypothesis in photosynthetic complexes have since concluded that interexciton coherences decay on a time scale too short to influence the outcome of energy transfer under physiological conditions [3]. A recent review situates radical-pair-based avian magnetoreception, rather than long-lived photosynthetic coherence, as the more defensible example of a genuinely quantum mechanism with a demonstrated functional biological output [1], [4].

Firefly bioluminescence has not, to date, been analyzed within this open-quantum-system language in a way that connects the molecular efficiency directly to an information-theoretic account of the resulting optical signal, despite the fact that the flash is not an incidental by-product but a communication signal used for species and mate recognition. Separately, the optical-wireless-communication community has begun to draw explicit design inspiration from bioluminescent signaling strategies for energy-efficient visible-light communication systems [10]. This paper connects these two strands. The contribution of this work is threefold. First, a coarse-grained three-level open-quantum-system model of the dioxetanone-to-oxyluciferin excitation step is formulated and solved exactly, and used to identify the parameter regime in which environmental dephasing assists, rather than degrades, the radiative yield. Second, a dimensionless regime parameter is defined that relates the coherent transfer time scale to the environmental dephasing time, giving a falsifiable criterion for whether a given set of molecular parameters places the system in a transport-optimal regime. Third, the molecular-layer efficiency is propagated through a biochemical regulation layer and into a Shannon-capacity-based information layer, so that the metabolic cost of delivering one bit of optical information can be related explicitly to the underlying quantum efficiency, providing a quantitative link between molecular quantum modeling and bio-inspired communication-system design.

The remainder of the paper is organized as follows. Section II analyzes related work in quantum biology, bioluminescence quantum chemistry and bio-inspired optical communication. Section III introduces the multiscale system model and the notation used throughout. Section IV develops the open-quantum-system model of the molecular layer. Section V describes the biochemical regulation layer. Section VI develops the information-theoretic layer. Section VII details the simulation methodology. Section VIII presents and discusses the numerical results. Section IX positions the novelty of the framework relative to existing quantum-biology literature and states the scope and limitations of the model. Section X concludes the paper.

## II. Related Work

### A. Quantum-Chemical Studies of Bioluminescence

QM/MM calculations of the firefly dioxetanone decomposition and of the subsequent keto-enol tautomerization of oxyluciferin inside the luciferase binding pocket have shown that the protein electrostatic environment strongly shapes the emission wavelength and the branching between radiative and non-radiative decay pathways [8], [9]. These studies confirm the presence of nonadiabatic electronic-structure features, including regions where ground- and excited-state potential energy surfaces approach one another, consistent with a conical-intersection-mediated mechanism for populating the emissive state. The present paper builds on this established quantum-chemical picture rather than attempting to replace it; the three-level model introduced in Section IV is a coarse-grained, rate-level abstraction of this electronic-structure physics, intended for efficiency and information-theoretic analysis rather than for spectroscopic prediction.

### B. Functional Quantum Effects in Biology

Dephasing-assisted, or environment-assisted, quantum transport was established theoretically for exciton transfer on dissipative quantum networks by Plenio and Huelga [2], and has since been investigated extensively in photosynthetic light-harvesting complexes and in engineered analog systems [4]. The competing hypothesis that long-lived electronic coherence itself, rather than an intermediate-dephasing transport optimum, is responsible for near-unity photosynthetic efficiency has been reassessed critically; a broad reanalysis found that interexciton coherences decay too quickly at physiological temperature to influence transfer outcomes [3]. Radical-pair-based avian magnetoreception remains the most extensively validated case of a spin-coherence-dependent mechanism with a demonstrated behavioral output [1]. This paper adopts the more conservative and better-supported ENAQT framework, rather than a long-lived-coherence framework, as the physical mechanism examined for the firefly excitation step.

### C. Bio-Inspired Optical Communication

Optical wireless and visible-light communication research has begun to draw architectural inspiration from bioluminescent and biological signaling strategies, motivated by the pressure to improve the energy efficiency of next-generation optical wireless links [10], [11]. This literature largely operates at the system and network layer, treating the light source as an engineered emitter with specified efficiency and modulation bandwidth. The present paper supplies a complementary, bottom-up quantum-molecular layer that can, in principle, set the achievable envelope for such emitter-efficiency parameters when the emitter itself is biologically inspired or biologically derived.

## III. Multiscale System Model

The overall biological energy-to-information conversion pathway is decomposed into four coupled layers, illustrated in Fig. 1: a molecular quantum layer, a biochemical layer, an organism-level regulation layer, and an information layer. Each layer produces outputs that parameterize the layer above it, so that a change in a molecular-layer quantity, such as the electronic coupling that mediates nonadiabatic population transfer, propagates through the biochemical and organism layers and ultimately changes the information rate that a receiving observer can extract per unit of metabolic energy expended by the emitting insect.

**Fig. 1.**
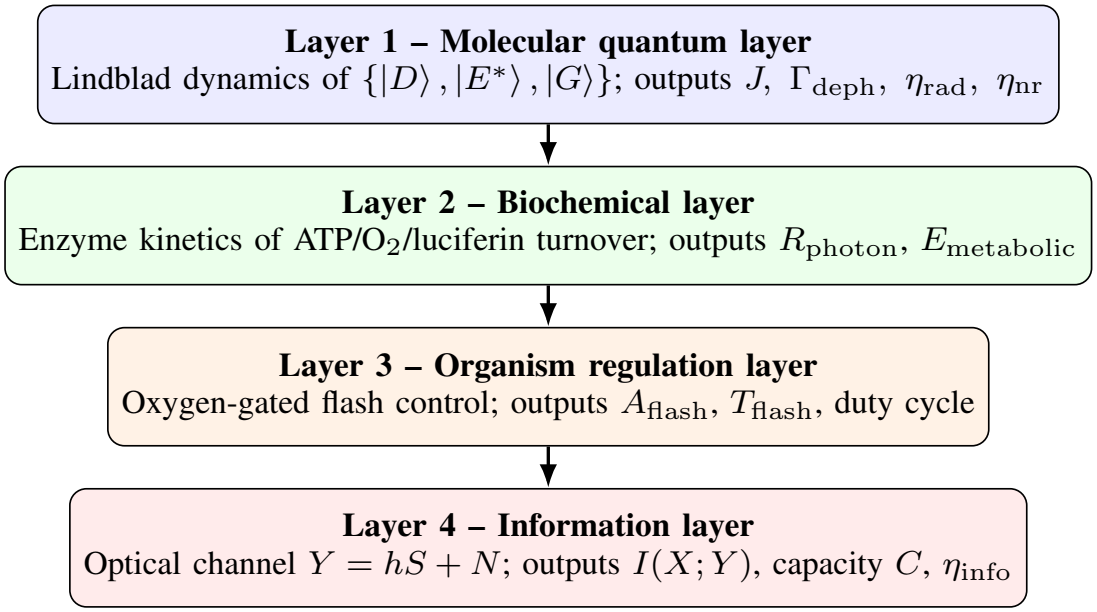
Multiscale decomposition of biological energy-to-information conversion. Each layer supplies parameters to the layer below; the molecular quantum layer analyzed in Section IV sets an upper bound on the radiative efficiency available to every layer above it.

**Fig. 2.**
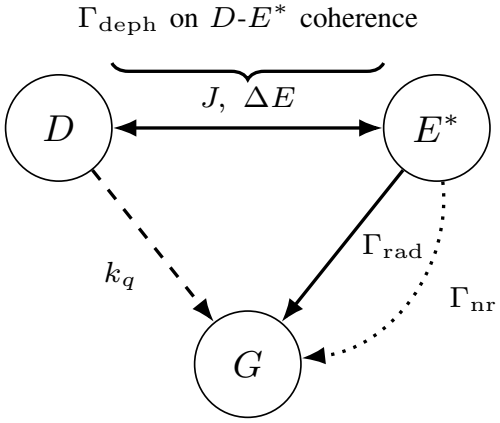
Reduced three-level scheme used for the molecular quantum layer. Solid arrow: radiative decay. Dotted arrow: non-radiative decay. Dashed arrow: classical quenching from the reactive intermediate. The bidirectional arrow denotes the coherently coupled, dephased *D*-*E*^*∗*^ subsystem.

The efficiency of the overall pathway is decomposed multiplicatively,

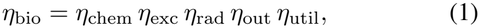

where *η*_chem_ is the efficiency with which the enzymatic reaction converts substrate into the reactive intermediate, *η*_exc_ is the branching fraction into the excited-state emitter as opposed to a dark quenching channel, *η*_rad_ is the branching fraction of the excited state into a radiative rather than non-radiative decay, *η*_out_ is the fraction of generated photons that escape the insect’s cuticle and lantern structure, and *η*_util_ is the fraction of escaped photons that are biologically useful, in the sense of falling within the detection bandwidth and behavioral response window of a conspecific receiver. This paper models *η*_exc_*η*_rad_ jointly through the Layer 1 open-quantum-system model, since in the three-level reduction of Section IV the excited-state formation step and the radiative branching step are not statistically independent once environmental dephasing couples them.

## IV. Open-Quantum-System Model of the Molecular Layer

### A. State Space and Hamiltonian

The reduced electronic state space is truncated to three states: the reactive intermediate |*D* ⟩, representing the dioxetanone-derived species immediately prior to nonadiabatic passage; the emissive excited state |*E*^*∗*^⟩, representing the first excited singlet of oxyluciferin; and the product ground state |*G*⟩, representing ground-state oxyluciferin after either radiative or non-radiative relaxation, or after direct quenching from |*D*⟩. The coherent part of the dynamics is generated by

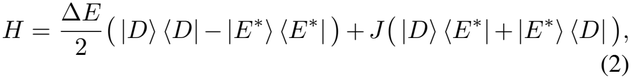

where Δ*E* is the energy mismatch between |*D* ⟩ and |*E*^*∗*^⟩ and *J* is the coherent coupling responsible for nonadiabatic population transfer between the two electronic manifolds. The state |*G*⟩ is not directly coupled by *H*; population reaches it only through dissipative channels.

### B. Lindblad Master Equation

The reduced density matrix *ρ*(*t*) evolves according to

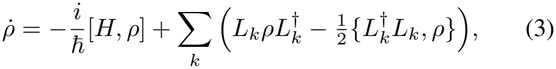

with four Lindblad operators representing, respectively, radiative decay of |*E*^*∗*^⟩ at rate Γ_rad_, non-radiative decay of |*E*^*∗*^⟩ at rate Γ_nr_, classical quenching of |*D*⟩ directly to |*G*⟩ at rate *k*_*q*_, and pure dephasing of the *D*-*E*^*∗*^ coherence at rate Γ_deph_:

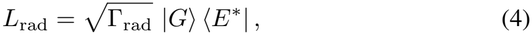

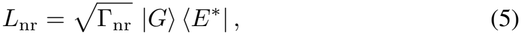

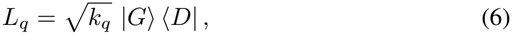

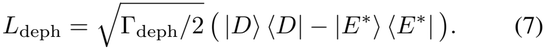

The system is initialized in *ρ*(0) = |*D*⟩ ⟨*D*|, representing a successful enzymatic event that has produced one reactive intermediate. The excited-state population trajectory, 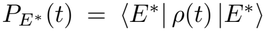, together with the constant decay rates, gives the radiative and non-radiative branching fractions accumulated over the lifetime of the event,

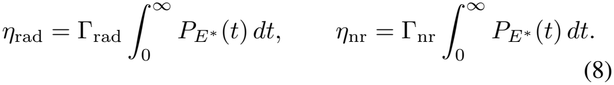

### C. Regime Parameter

To characterize the interplay between coherent transfer and environmental dephasing, a dimensionless regime parameter is defined,

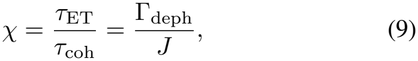

where *τ*_ET_ ∼ 1*/J* is the characteristic coherent excitation-transfer time and *τ*_coh_ ∼1*/*Γ_deph_ is the coherence lifetime. For *χ*≪ 1 the *D*-*E*^*∗*^ subsystem evolves coherently on a time scale much faster than dephasing, and population transfer is limited primarily by the energy mismatch Δ*E* when Δ*E* ≫*J* . For *χ*≫ 1 dephasing is fast enough to localize the population through a quantum Zeno-like effect, again suppressing transfer. An interior value of *χ*, for which dephasing is fast enough to overcome the energy mismatch by an incoherent-hopping-like mechanism but not so fast as to freeze the population, maximizes *η*_rad_. This is the biological analogue of the ENAQT optimum identified in photosynthetic transport networks [2].

## V. Biochemical Regulation Layer

The molecular-layer efficiency computed from Eq. (8) enters the biochemical layer as a fixed branching parameter multiplying the enzymatic turnover rate. The photon generation rate is modeled by Michaelis-Menten-like enzyme kinetics for the luciferin-luciferase-ATP-O_2_ system,

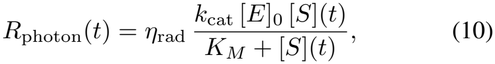

where [*S*](*t*) is the instantaneous luciferin concentration, [*E*]_0_ is the total luciferase concentration, *k*_cat_ is the catalytic turnover rate and *K*_*M*_ is the Michaelis constant. The corresponding metabolic energy expenditure per photon-generating event, *E*_metabolic_, is set by the free energy of ATP hydrolysis and of the luciferin-oxygen oxidation step, and is treated in this paper as a fixed, literature-based constant per turnover rather than as an independently fitted quantity, since the objective here is to analyze how the quantum-layer efficiency propagates through the pathway rather than to recompute the biochemical thermodynamics from first principles. Organism level regulation, in which oxygen delivery to the photocytes gates the flash waveform *A*_flash_(*t*) and duty cycle [7], is treated as an amplitude and timing envelope applied to *R*_photon_(*t*) and is not simulated in detail in this paper; it is included in Fig. 1 for completeness of the multiscale picture and is identified in Section X as a direction for subsequent work.

## VI. Information-Theoretic Layer

### A. Signal and Channel Model

The flash train is modeled as a superposition of pulses, *S*(*t*) = ∑_*k*_ *A*_*k*_ *p*(*t −t*_*k*_), where *p*(*t*) is a normalized single-flash waveform and *A*_*k*_ encodes the information-bearing amplitude of the *k*-th flash. A receiving conspecific observes

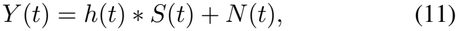

where *h*(*t*) is the free-space optical channel impulse response and *N* (*t*) is additive background and detector noise. Under a Gaussian-noise, intensity-modulated approximation, the instantaneous received signal-to-noise ratio is proportional to the number of collected signal photons per symbol interval, which is in turn proportional to the molecular-layer radiative efficiency *η*_rad_ through Eq. (10),

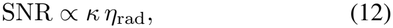

where *κ* collects the channel gain, receiver aperture, background photon flux and detector responsivity into a single scaling constant.

### B. Capacity and Information Efficiency

Treating the channel as a simplified additive white Gaussian noise channel of bandwidth *B* gives the familiar Shannon capacity expression,

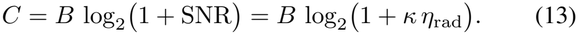

The quantity of central biological and engineering interest is the information delivered per unit metabolic energy expended by the emitting organism,

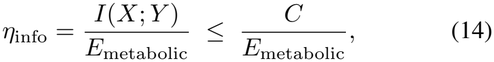

where *I*(*X*; *Y* ) is the mutual information between the transmitted flash code *X* and the received optical signal *Y*, and *E*_metabolic_ is the metabolic energy input identified in Section V. Because *η*_rad_ enters Eq. (13) only logarithmically through the SNR while it enters the photon generation rate of Eq. (10) linearly, an increase in molecular-layer radiative efficiency yields diminishing, but always positive, returns in delivered information rate per unit metabolic energy, a relationship quantified in Section VIII.

## VII. Simulation Methodology

All molecular-layer results are obtained from Eq. (3) by exact propagation rather than by stepwise numerical integration. The density matrix *ρ* is vectorized column-wise into a nine-component vector vec(*ρ*), and Eq. (3) is rewritten as 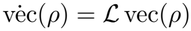 with a constant 9 × 9 Liouvillian superoperator ℒ built from Kronecker products of *H* and of the four Lindblad operators. Because ℒ is time-independent for each fixed parameter set (*J*, Δ*E*, Γ_rad_, Γ_nr_, *k*_*q*_, Γ_deph_), the exact solution vec(*ρ*(*t*)) = exp(ℒ*t*) vec(*ρ*(0)) is computed with the Padé-based matrix exponential routine of SciPy. This removes the integration-time-step error that a fixed-step Runge-Kutta solver would introduce, which matters here because the coherent Rabi frequency 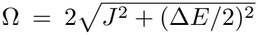 spans more than two orders of magnitude across the parameter sweeps reported below. All rates are expressed in units of inverse nanoseconds; the fixed parameters are Γ_rad_ = 0.02 ns^*−*1^, Γ_nr_ = 0.03 ns^*−*1^, *k*_*q*_ = 0.05 ns^*−*1^ and Δ*E* = 6 ns^*−*1^, chosen so that the radiative and non-radiative decay channels are slow relative to the coherent coupling and dephasing rates that are swept, consistent with the separation of electronic (femtosecond-to-picosecond) and radiative (sub-nanosecond-to-nanosecond) time scales established by the QM/MM literature on oxyluciferin [8]. This coarse-grained rate-model parameterization is used for its numerical tractability and its ability to isolate the coherent-versus-dissipative competition of interest; it is not fitted to a specific experimental photon-counting data set, and the reported efficiencies should be read as illustrating the qualitative regime structure of Eq. (9) rather than as quantitative predictions for a specific firefly species.

Four numerical experiments are performed. First, *η*_rad_ is computed as a function of Γ_deph_, swept logarithmically over [10^*−*2^, 10^2.5^] ns^*−*1^, for four fixed values of *J* . Second, the population trajectories *P*_*D*_(*t*), 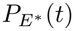 and *P*_*G*_(*t*) are computed at a representative coupling *J* = 4 ns^*−*1^ for weak, intermediate and strong dephasing. Third, *η*_rad_ is computed as a function of the regime parameter *χ* of Eq. (9) at fixed *J* = 4 ns^*−*1^. Fourth, *η*_rad_ is computed over a two-dimensional grid in (*J*, Γ_deph_) to visualize the full efficiency landscape.

In every case, the propagation time window and the number of time samples are chosen adaptively so that the sampling interval satisfies the Nyquist criterion for the fastest Rabi frequency present at that parameter point, and the integration window extends to at least fifteen times the slowest decay time constant, 1*/* min(Γ_rad_, Γ_nr_, *k*_*q*_), so that the population has fully decayed and the efficiency integral of Eq. (8) has converged to within numerical precision. The efficiency integral itself is evaluated by the trapezoidal rule on the resulting population trajectory. The information-layer curves of Section VIII-D are generated directly from the closed-form expressions of Eqs. (13)-(14) using the *η*_rad_ values obtained from the molecular-layer simulation, for three representative values of the channel-and-background scaling constant *κ*. All simulation code is implemented in Python 3 using NumPy and SciPy, and all figures are generated with Matplotlib directly from the saved simulation output, so that the reported figures and the underlying numerical data are reproducible from the same script.

## VIII. Results and Discussion

### A. Population Dynamics

Fig. 3 shows the population trajectories *P*_*D*_(*t*), 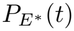 and *P*_*G*_(*t*) at *J* = 4 ns^*−*1^ for three dephasing rates. Under weak dephasing (left panel), the *D*-*E*^*∗*^ subsystem exhibits pronounced coherent (Rabi-like) oscillations, and because Δ*E* ≫ *J* at this coupling, the time-averaged transfer of population into *E*^*∗*^ is limited, so that a substantial share of the population instead leaks to *G* through the classical quenching channel *k*_*q*_ while remaining trapped in *D*. Under intermediate dephasing (middle panel), the oscillations are suppressed and the population moves smoothly from *D* into *E*^*∗*^ and then into *G*, with a higher peak *E*^*∗*^ occupation than in the weak-dephasing case. Under strong dephasing (right panel), transfer into *E*^*∗*^ is again reduced, consistent with dephasing-induced localization of the population in *D*.

**Fig. 3.**
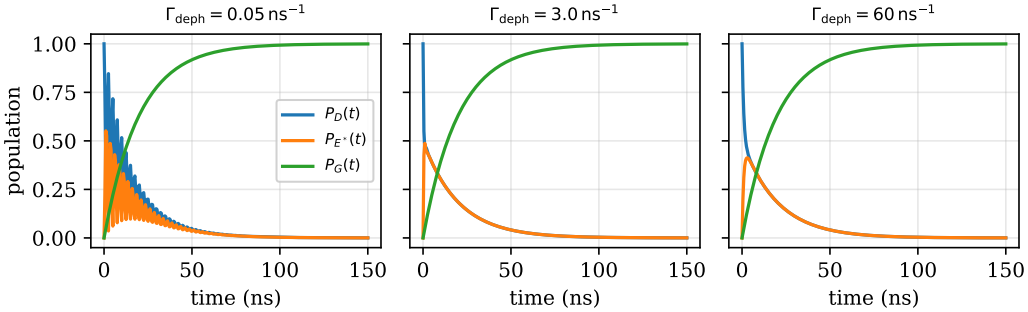
Population dynamics of |*D*⟩, |*E*^*∗*^⟩ and |*G*⟩ at *J* = 4 ns^*−*1^ for weak (Γ_deph_ = 0.05 ns^*−*1^), intermediate (3.0 ns^*−*1^) and strong (60 ns^*−*1^) dephasing. Intermediate dephasing yields the smoothest and most complete transfer of population through the emissive state *E*^*∗*^.

### B. Environment-Assisted Radiative Yield

Fig. 4 shows *η*_rad_ as a function of Γ_deph_ for four values of *J* . For weak coupling (*J* = 0.5 ns^*−*1^), *η*_rad_ rises from below 0.01 in the coherence-dominated limit to a peak near 0.125 around Γ_deph_ ≈6 ns^*−*1^ before falling toward 0.02 in the strongly dephased, Zeno-suppressed limit; the interior maximum is the biologically relevant regime in which environmental fluctuations assist, rather than degrade, the excitation-transfer efficiency. As *J* increases relative to the fixed detuning Δ*E* = 6 ns^*−*1^, the peak flattens and shifts to lower Γ_deph_, and for *J* = 20 ns^*−*1^ the curve is nearly independent of dephasing, because coherent coupling alone is already strong enough to overcome the energy mismatch. This behavior is the biochemical analogue of the coupling-versus-disorder trade-off identified for photosynthetic exciton networks [2], and it supports the design principle proposed in Section I: maximal radiative efficiency does not require maximal electronic coupling, but rather a balance between coupling, energetic mismatch and environmental noise.

**Fig. 4.**
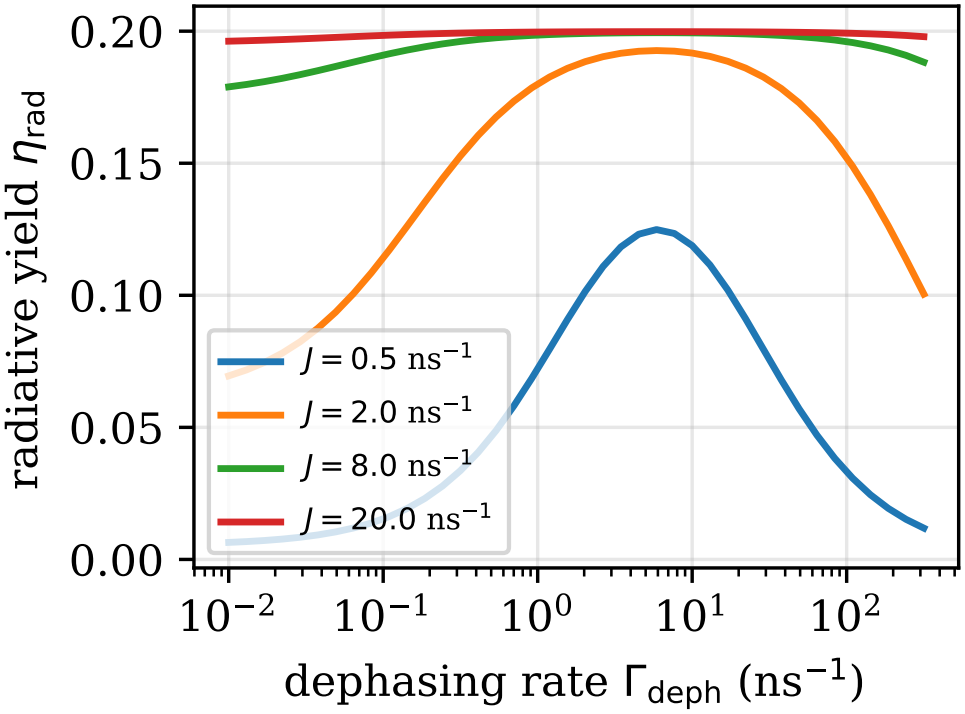
Radiative yield *η*_rad_ as a function of dephasing rate Γ_deph_, for four values of the coherent coupling *J*, at fixed detuning Δ*E* = 6 ns^*−*1^. An interior optimum is visible for weak-to-intermediate coupling.

Fig. 5 presents the same quantity over the full (*J*, Γ_deph_) plane. The efficiency landscape separates into a low-efficiency band at small *J* and small Γ_deph_, where the population remains coherently trapped by the energy mismatch, a broad high-efficiency plateau once *J* exceeds roughly 2-3 ns^*−*1^ or once dephasing reaches the intermediate regime, and a slow decline at the largest dephasing rates sampled, consistent with the onset of Zeno suppression.

**Fig. 5.**
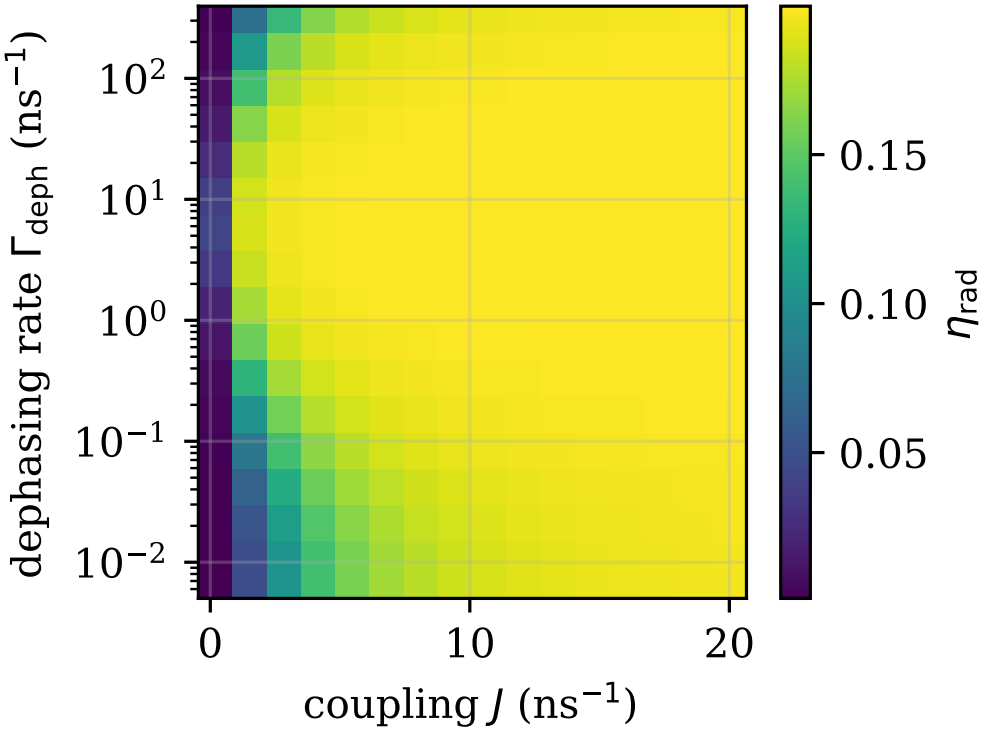
Radiative yield *η*_rad_ over the full (*J*, Γ_deph_) plane.

### C. Regime Parameter

Fig. 6 shows *η*_rad_ as a function of the regime parameter *χ* = Γ_deph_*/J* at fixed *J* = 4 ns^*−*1^. The radiative yield rises monotonically from the coherence-dominated limit *χ* ≪ 1, peaks close to *χ* ≈ 1, and then falls off toward the Zeno-suppressed limit *χ* ≫ 1. This confirms that *χ*∼ *O* (1) is the operationally useful criterion for identifying whether a given molecular system, characterized by measured or computed values of *J* and Γ_deph_, is likely to sit near its transport-optimal point, and it gives a concrete, falsifiable target for future QM/MM or spectroscopic parameter extraction: a biologically optimized emitter should be expected to exhibit *χ* = O(1) rather than *χ* ≪ 1 or *χ* ≫ 1.

**Fig. 6.**
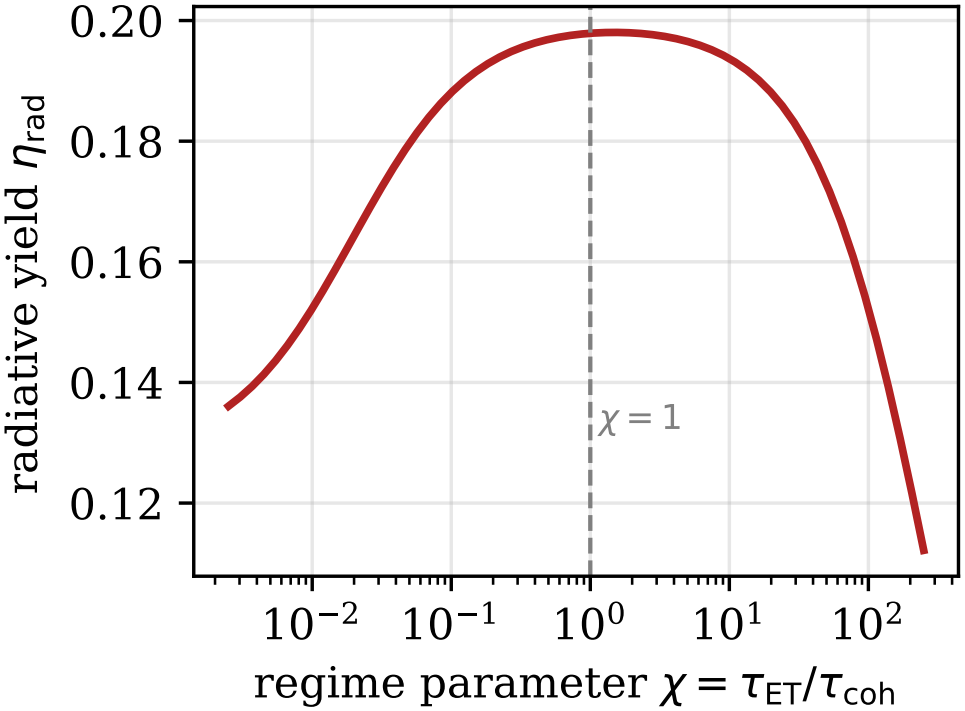
Radiative yield *η*_rad_ as a function of the regime parameter *χ* = *τ*_ET_*/τ*_coh_ = Γ_deph_*/J* at fixed *J* = 4 ns^*−*1^. The dashed line marks *χ* = 1.

### D. Propagation to the Information Layer

Fig. 7 shows the information efficiency *C/E*_metabolic_ of Eq. (14) as a function of the molecular-layer radiative efficiency *η*_rad_, for three values of the channel-and-background scaling constant *κ*. Because the capacity depends on *η*_rad_ only through the logarithm of the SNR, the curves rise steeply at low *η*_rad_ and flatten at higher efficiency, indicating that the marginal information-per-metabolic-energy benefit of a further increase in radiative efficiency is largest precisely in the low-efficiency regime. This links the molecular design question of Sections IV and VIII-A-C, how to maximize *η*_rad_ through the balance of *J*, Δ*E* and Γ_deph_, directly to the systems-level, bio-inspired communication-design question of how much optical signaling capacity a given metabolic energy budget can support.

**Fig. 7.**
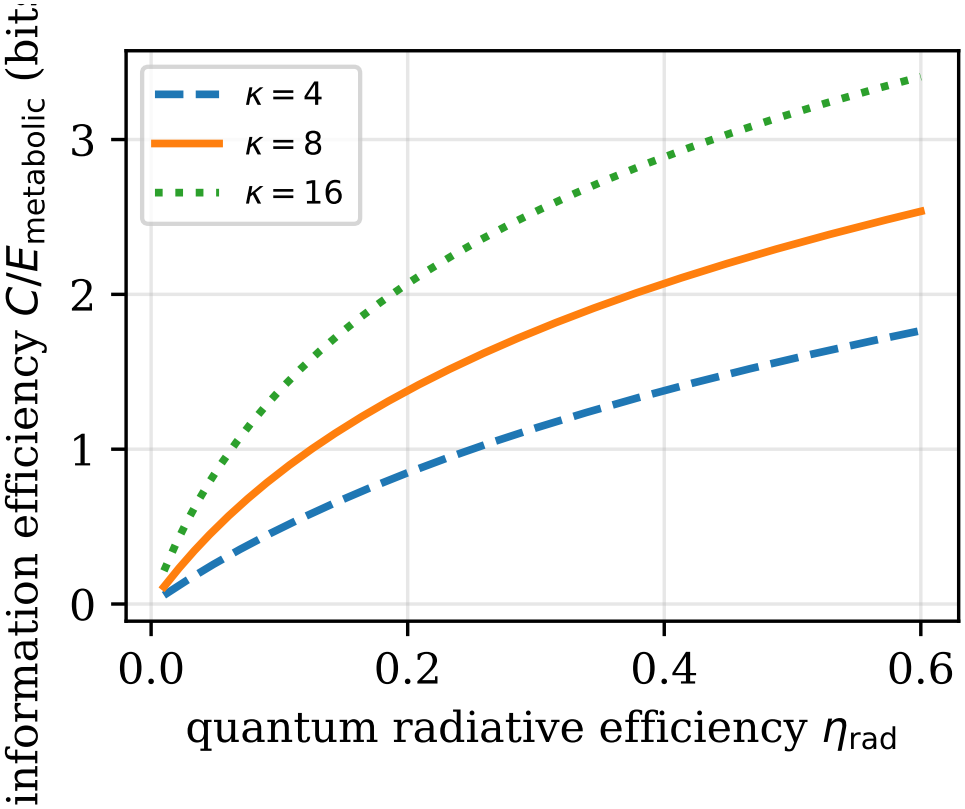
Information efficiency *C/E*_metabolic_ (Eq. (14)) as a function of the molecular-layer radiative efficiency *η*_rad_, for three values of the channel gain and background scaling constant *κ* of Eq. (12).

## IX. Scope, Novelty and Limitations

The results above should be interpreted with the same caution that the broader quantum-biology literature has learned to apply to claims of functional quantum effects [3]. The three-level model of Section IV is a coarse-grained reduction of a much higher-dimensional electronic-structure problem that has been analyzed in far greater chemical detail by QM/MM and multireference quantum-chemical studies [8], [9]; it is not a substitute for those calculations, and the specific numerical values of *J*, Δ*E* and Γ_deph_ used here are illustrative rather than fitted to a specific spectroscopic or photon-counting data set for a named firefly species. The claim advanced in this paper is narrower and, the authors believe, more defensible than a general statement that fireflies exploit quantum coherence: within the reduced model, an environment-assisted transport mechanism analogous to the one established for photosynthetic exciton networks [2] can account for a non-monotonic dependence of radiative efficiency on environmental dephasing, and the regime parameter *χ* of Eq. (9) gives a concrete, testable condition, *χ* = *O* (1), under which this mechanism would be expected to operate in a biologically optimized system. Testing this prediction against QM/MM-derived values of *J* and against experimentally accessible dephasing rates for the oxyluciferin binding pocket is identified as the primary empirical next step. The principal novelty claimed here is not the application of quantum mechanics to bioluminescence, a territory already well established by the QM/MM literature analyzed in Section II-A, but the explicit multiscale coupling of a molecular-layer open-quantum-system efficiency model to an information-theoretic account of the resulting optical signal, in a form that can be benchmarked against, and can inform the design of, bio-inspired optical wireless communication systems [10].

## X. Conclusion and Future Work

This paper developed a multiscale, open-quantum-system framework for the energy-to-information conversion efficiency of firefly bioluminescence. A coarse-grained three-level Lindblad model of the dioxetanone-to-oxyluciferin excitation step was solved exactly and shown to exhibit an environment-assisted transport regime, in which an intermediate environmental dephasing rate maximizes the radiative quantum yield relative to both the fully coherent and the strongly dephased limits, a result consistent with the general ENAQT mechanism established for photosynthetic exciton transport. A dimensionless regime parameter, *χ* = Γ_deph_*/J*, was introduced to characterize this trade-off and to provide a falsifiable, parameter-explicit criterion for biologically optimized operation. The molecular-layer efficiency was then propagated through a simplified biochemical layer and into a Shannon-capacity-based information layer, quantifying how molecular quantum efficiency bounds the information rate deliverable per unit metabolic energy and connecting the model to the growing body of work on bio-inspired, energy-efficient optical wireless communication. Future work should replace the illustrative rate parameters of Section VII with values extracted directly from QM/MM and multireference excited-state calculations for specific luciferin/luciferase systems, extend the model to include an explicit vibrational (Holstein-type) bath rather than a Markovian pure-dephasing channel, incorporate the organism-level oxygen-gated flash-control layer explicitly rather than treating it as an envelope, and benchmark the resulting information-efficiency predictions against measured firefly flash statistics and against engineered bio-inspired visible-light-communication testbeds.

## Acknowledgment

The authors acknowledge the Department of Electrical and Electronics Engineering, BITS Pilani, Pilani Campus, for research support.

